# Closed-end gene prediction generates antisense shadow candidates in the human gut microbiome protein catalog

**DOI:** 10.64898/2026.12.18.775322

**Authors:** Genan Wang, Nathan Crook

## Abstract

Many proteins encoded by gut bacteria lack functional annotation. Among these, orphan genes, which lack detectable homologs outside their species, have attracted interest as a potential source of adaptation and new protein functions. However, some predicted orphan genes may result from gene prediction errors. In this study, we clustered the 631,104 predicted orphan proteins using sparse autoencoder (SAE) features derived from the protein language model ESMC-6B. Proteins in two of the four clusters were often found in highly fragmented metagenome-assembled genomes (MAGs) and were enriched for proteins matching the opposite-strand translations of protein-coding genes. These observations led us to examine Prodigal’s closed-end option (-c), which excludes partial genes at contig ends. When we allowed partial genes during the reannotation of the 133,204 genome assemblies, 191,397 (30.33%) predicted orphan genes were replaced by partial coding sequences on the opposite strand. We termed these original predictions antisense shadow candidates (ASCs). Interestingly, 45.23% of orphan genes that are expressed are predicted to be ASCs. We further randomly selected 100 metagenome-assembled genomes (MAGs) from different samples for each of 229 human gut bacterial species, generating 22,900 MAGs. Across these 22,900 MAGs, ASCs represented 0.46% of all predicted proteins. However, removing them reduced the number of hypothetical protein families by 6.48% in those genomes. These findings suggest that ASCs may account for a substantial portion of predicted orphan genes and inform the annotation of MAG-based gene catalogs.

## Introduction

The human gut microbiome harbors hundreds of bacterial species whose physiology plays an increasingly recognized role in human health^1^. As such, researchers are interested in functionally annotating genes in human gut microbes^2^. In 2010, Qin et al. constructed a catalog of 3.3 million nonredundant microbial genes from 124 individuals^3^. A decade later, Almeida et al. compiled 204,938 nonredundant genomes representing 4,644 prokaryotic species, including 4,616 bacterial and 28 archaeal species, in the Unified Human Gastrointestinal Genome (UHGG) catalog^4^. The protein sequences in the Unified Human Gastrointestinal Protein (UHGP) catalog were computationally predicted from the UHGG using Prokka and Prodigal^5,6^. However, 41.5% of the more than 170 million protein sequences in the UHGP-100 (representing proteins in the UHGG clustered at 100% amino acid sequence identity) remain poorly characterized^4^.

Among these poorly characterized sequences, orphan genes, defined as genes that are restricted to a single species, are of particular interest because they may represent recently evolved genes. Vakirlis and Kupczok identified 631,104 species-specific orphan genes across the 4,644 species of the UHGG catalog^7^. Chen et al. subsequently found that 217,680 (34.49%) of 631,104 orphan genes were supported by transcriptional evidence from 4,969 human gut metatranscriptomic libraries, whereas 337,985 (53.55%) showed no detectable expression^8^. Therefore, the physiological relevance of these predicted orphan genes remains uncertain.

The development of protein language models (PLMs) has provided new ways to functionally annotate uncharacterized proteins. Lin et al. developed ESMFold and predicted the structures of more than 617 million metagenomic proteins^9^. Simon and Zou used sparse autoencoders (SAEs) to identify interpretable features associated with protein structural motifs, binding sites, and functional domains^10^. Thus, SAEs could be a new way to predict the function of orphan genes.

However, before studying the functions of predicted orphan proteins, it is important to determine whether these orphan genes actually encode proteins. This is because gene prediction and annotation are increasingly automated. Eberhardt et al. reported that spurious open reading frames can occur on the opposite strand of a genuine gene or in a different, overlapping reading frame^11^. Such ORFs have been termed shadow ORFs^12^. Previous studies have also shown that short spurious protein sequences can yield high-confidence structural predictions^13,14^. However, how spurious protein sequences arise in metagenome-assembled genomes and how much they affect current gene databases remain unclear.

Here, we examined 631,104 predicted orphan proteins from the UHGG database^4,7^ using SAE features and identified a large portion that occur on the opposite strand of protein-coding genes whose coding sequences are interrupted at contig ends. We refer to these ORFs as “antisense shadow candidates”. We further assessed the prevalence of these candidates in the UHGG database and their potential impact on estimates of protein-family diversity.

## Methods

### Genome and protein datasets

We used three versions of the Unified Human Gastrointestinal Genome (UHGG) database, originally built by Almeida et al.^4^. UHGG v1.0 (July 2020) was used to retrieve the original genome assemblies of the 631,104 predicted orphan genes identified by Vakirlis and Kupczok^7^. UHGG v2.0.2 (January 2024), which has been used in previous human gut microbiome studies^15,16^, was used to construct our opposite-strand reference library. We also used the latest release of the UHGG catalog v3.0 (September 2026) to investigate ASC accumulation as genomic sampling increased.

### Protein sequences and SAE-based clustering

We used ESMC-6B with a pretrained sparse autoencoder (SAE) to extract 16,384 features per amino acid residue from layer 60 of the model^17^. Layer 60 is an internal layer of ESMC-6B that represents each amino acid residue in the context of the entire protein sequence. For each protein, we averaged each SAE feature across all amino acid residues and performed principal component analysis (PCA) on the resulting feature vectors. We applied *k*-means clustering to the first three principal components using scikit-learn v1.9.1. To determine the appropriate number of clusters, we calculated the mean silhouette score, which measures how closely each protein is grouped with proteins in its own cluster relative to those in the nearest neighboring cluster. We tested *k* values from 2 to 20 and selected *k* = 4, which yielded the highest mean silhouette score on a fixed random sample of 4,500 proteins^18^. We then selected proteins of similar lengths (≤10% difference in lengths within each set) from the four clusters and predicted their structures using ESMFold2.1-Fast^17^. We translated the opposite strand of each gene in all three reading frames and selected the longest stop-free fragment (≥30 amino acids) for protein structure prediction. We used the predicted local distance difference test (pLDDT) to assess the confidence of the predicted protein structure. We then compared the mean pLDDT scores of each orphan protein and its opposite-strand translation using two-sided paired Wilcoxon signed-rank tests with Holm correction.

### Identification of antisense shadow candidates

To test whether predicted orphan proteins align with opposite-strand translations of annotated protein-coding genes, we translated the opposite strands of Pfam- or eggNOG-annotated genes from 4,744 UHGG v2.0.2 representative genomes in all three reading frames and constructed a protein library containing stop-free fragments of at least 60 amino acids. We searched all predicted orphan proteins against this library using DIAMOND BLASTP v2.2.5^19^ (E-value ≤ 10^−5^). We also aligned the coding sequences of all predicted orphan genes to the coding sequences of these annotated genes using BLASTN v2.17.0^20^ (E-value ≤ 10^−5^).

To determine why the orphan proteins aligned to the opposite strand, we used Pyrodigal v3.7.1^21^ twice for each of the 133,204 UHGG v1.0 assemblies, changing only the closed-end setting: once with closed ends enabled and once with closed ends disabled. We classified an annotated ORF as an ASC if it was reproduced with closed ends enabled and replaced by a partial ORF on the opposite strand covering ≥80% of its length when closed ends were disabled. We excluded same-strand extensions retaining the original stop codon.

### Expressed orphan genes

We obtained a metatranscriptomic coverage matrix for 631,104 predicted orphan genes from Chen et al.^8^ for ASCs analysis. Following their selection threshold, we classified genes with coverage ≥ 1.2 in at least two libraries as expressed orphan genes (EOGs), and matched the expressed orphan genes (EOGs) to our ASCs list using gene IDs.

### Protein family analysis

We selected bacterial MAGs with ≥90% completeness and ≤5% contamination from UHGG v3.0. For each of the 229 species represented by at least 100 samples across five or more studies, we randomly selected 100 MAGs from different samples. We then clustered proteins from 1, 2, 5, 10, 20, 50, and 100 MAGs per species using MMseqs2 Linclust v15-6f452^22^ with three random sampling orders. We considered a protein family hypothetical if all its members were annotated as hypothetical proteins.

We repeated clustering after removing either ASCs or an equal number of control proteins matched by MAG, annotation status, and length. We compared the percentage of hypothetical protein families lost using a two-sided paired Wilcoxon signed-rank test. We assessed correlations with genome GC content, N50, and contig count using Spearman’s rank correlation. All statistical analyses were performed in R v4.5.2.

## Results and discussion

### Several orphan gene clusters are associated with fragmented MAG assemblies

We first tested whether SAE amino acid sequence features could group predicted orphan proteins from the human gut microbiome. For each residue in the 631,104 predicted orphan proteins, we obtained 16,384 sparse autoencoder (SAE) features. For each protein, we averaged each SAE feature across all amino acid residues, resulting in a single 16,384-dimensional vector for each protein. We then performed principal component analysis and found that the first three principal components accounted for 23.72% of the total variance in the resulting feature vectors. We then applied *k*-means clustering to these three principal components. Among the *k* values tested (2–20), the mean silhouette score was highest at *k* = 4 (0.595), yielding four clusters (Fig. 1a).

**Figure 1.**
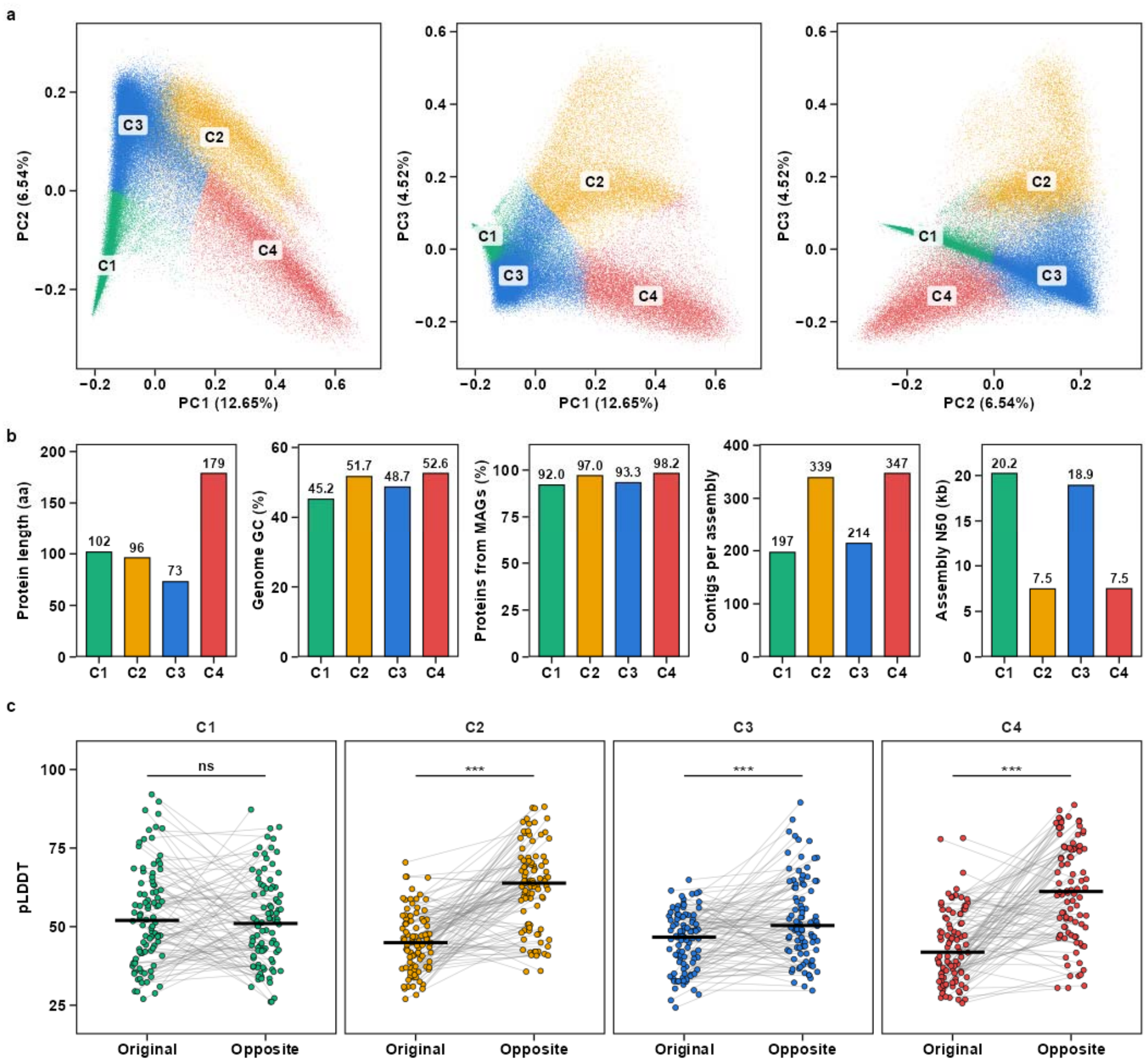
Clusters of 631,104 predicted orphan proteins. (a) PCA of mean SAE features, colored by *k*-means cluster (C1 to C4). (b) Protein length, genome GC content, percentage of predicted orphan proteins derived from MAGs, contigs per assembly, and assembly N50 in each cluster. (c) Mean pLDDT of the original protein and the opposite-strand translation in 94 matched sets. Bars show medians (*** *P* < 0.001, ns, not significant).

We next examined what distinguished the proteins in these four clusters (Fig. 1b). Proteins in C4 were, on average, more than twice as long as those in C3 (179 vs. 73 amino acids). The mean protein lengths in C1 and C2 were similar (102 and 96 amino acids, respectively). The mean GC content of the source genomes ranged from 45.2% in C1 to 52.6% in C4. Based on the genome type reported in the UHGG metadata, 92.0%, 97.0%, 93.3%, and 98.2% of the predicted orphan proteins in C1, C2, C3, and C4, respectively, were derived from metagenome-assembled genomes (MAGs), and the remaining proteins came from isolate genomes.

Interestingly, although proteins in C2 and C4 differed considerably in length, both groups were associated with more fragmented genome assemblies. The median numbers of contigs per assembly were 339 and 347 in C2 and C4, respectively, compared with 197 in C1 and 214 in C3. Similarly, the median assembly N50 was approximately 7.5 kb in both C2 and C4, compared with 20.2 and 18.9 kb in C1 and C3, respectively. Given the greater fragmentation of the genome assemblies associated with C2 and C4, we wondered whether some of their protein-coding genes were interrupted at contig ends and therefore missed during gene prediction and whether the opposite strand yielded higher structure-prediction confidence scores than their corresponding orphan proteins across the four clusters. We selected 94 matched sets of four orphan proteins, one from each cluster. Using ESMFold2.1-Fast, we predicted the structures of these 376 orphan proteins and the longest stop-free translations of the opposite strands of their corresponding genes. Interestingly, the median difference in mean pLDDT between the opposite-strand translations and the predicted orphan proteins was +16.79 in C2 and +20.04 in C4, compared with +3.18 in C3 and −0.39 in C1 (Fig. 1c). Together, these findings indicate that several clusters within orphan genes are associated with fragmented assemblies and that these C2- and C4-derived orphan genes lie on the opposite strand of a DNA sequence that could encode a protein with a greater predicted folding score.

### Identification of antisense shadow candidates in the human gut orphan gene catalog

Because genes on the opposite strand often have a higher pLDDT than the orphan gene coding sequence in the C2 and C4 clusters, we asked whether some predicted orphan genes originated from the opposite strand of a more well-characterized protein. To investigate this possibility, we selected 9,416,106 genes with Pfam or eggNOG annotations across 4,744 genomes from UHGG v2.0.2. We translated the opposite strands of these genes in all three reading frames and constructed a library of 32,413,560 amino acid sequences. We then performed a DIAMOND BLASTP search (E-value ≤ 10^−5^) against this library using all 631,104 predicted orphan proteins.

The results indicated that 179,518 (28.45%) predicted orphan proteins matched this opposite-strand library. Of these, 123,103 predicted orphan proteins (19.51%) matched the opposite-strand library with ≥90% amino acid identity and an alignment length >50% of the orphan protein length. To test whether this result depended on amino acid comparisons, we repeated the search at the DNA level. We compared the coding sequences of all 631,104 predicted orphan genes to the coding sequences of the same 9,416,106 annotated genes using BLASTN (E-value ≤ 10^−5^). The results indicated that 239,584 predicted orphan genes (37.96%) matched the opposite strand of an annotated gene. Among them, 161,805 (25.64%) showed ≥90% nucleotide identity over an alignment length greater than half the orphan gene length. Interestingly, the proportion of predicted orphan proteins matching the opposite-strand library was higher in C2 (71.5%) and C4 (78.1%) than in C1 (6.6%) and C3 (17.9%). Although C2 and C4 collectively accounted for only 25.3% of all predicted orphan proteins, they contained 66.5% of total opposite-strand library matches. The DNA search showed the same pattern, with matches in 81.95% of C2 and 82.44% of C4 compared with 10.36% of C1 and 33.65% of C3. This enrichment was consistent with the increases in pLDDT observed for the opposite-strand translations in C2 and C4 (Fig. 1c).

Overall, these findings suggested that some predicted orphan genes may have been incorrectly predicted on the opposite strands of protein-coding genes interrupted at contig ends. We refer to such ORFs as antisense shadow candidates.

### Closed-end gene prediction contributes to antisense shadow candidates

C2 and C4, the two clusters associated with more fragmented genome assemblies (Fig. 1b), also had the highest proportions of predicted orphan proteins matching the opposite-strand library. To understand how fragmented assembly might contribute to this effect, we revisited the genome assembly and annotation procedures used to construct the UHGG database^4^. We found that Prokka v1.13.3^5^ was used to predict protein-coding genes using Prodigal v2.6.3 with the closed-end option^4^. This option prevents predicting incomplete genes that extend beyond contig boundaries. Therefore, we asked whether this setting contributed to antisense shadow candidates in fragmented assemblies.

To investigate this possibility, we compared gene predictions with and without the -c option using a MAG of *Bilophila wadsworthia* (GUT_GENOME228274) from UHGG v1.0 as an example (Fig. 2). With the -c option enabled, three consecutive CDSs encoding hypothetical proteins were predicted on the negative strand of contig 1018. Two of these proteins, GUT_GENOME228274_02767 and GUT_GENOME228274_02768, were previously identified as orphan proteins and were both assigned to C2 in our analysis.

**Figure 2.**
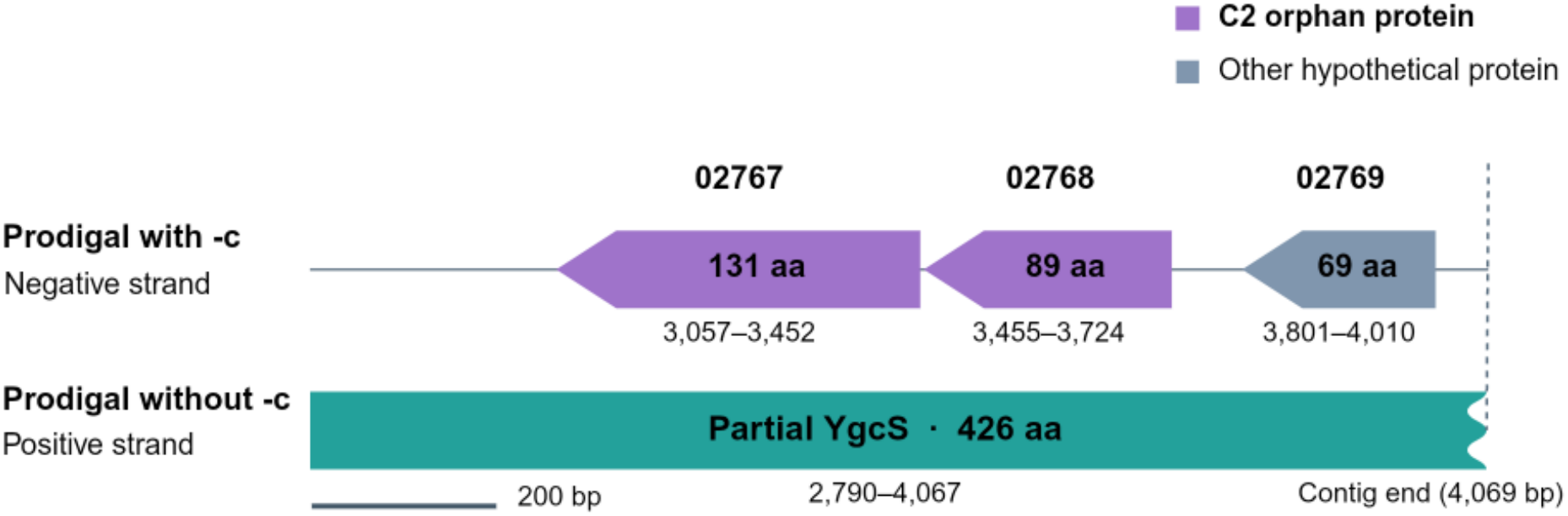
Example locus at a contig end in a *Bilophila wadsworthia* MAG. With the closed-end option (-c), Prodigal predicted three ORFs on the negative strand. Without -c, it predicted one partial ORF on the positive strand, identical to the first 426 residues of YgcS in an isolate genome.

When we turned off the -c option in Prodigal, all three CDSs disappeared, and a single partial CDS encoding a 426-amino-acid protein appeared on the opposite strand. Interestingly, this protein shared 100% amino acid identity over its entire length with the first 426 amino acids of a 437-amino-acid protein annotated as the inner membrane metabolite transporter YgcS in an isolate genome of the same species.

We then retrieved the 133,204 UHGG v1.0 genome assemblies from which the 631,104 predicted orphan genes originated. As described above, 179,518 (28.45%) of these predicted orphan proteins matched our opposite-strand library. We then repeated gene prediction using Pyrodigal with and without the closed-end setting. Among orphan genes whose predicted proteins matched the opposite-strand library, 141,117 of 179,518 (78.61%) were replaced by partial ORFs on the opposite strand when partial genes were allowed at contig ends, compared with 50,280 of 451,586 (11.13%) without a match. Overall, based on this analysis, we classify 191,397 (30.33%) of the 631,104 predicted orphan genes as antisense shadow candidates (ASCs). Supporting this observation, Stamboulian et al. identified 22,658 putative ORFs with metaproteomic support that Prokka missed in human gut bacteria. Among them, 10,807 (47.7%) overlapped predicted genes on the opposite strand, and 6,734 (29.7%) overlapped predicted genes in a different reading frame on the same strand^23^. Our results further suggest that genome fragmentation and Prodigal’s closed-end setting may contribute to this phenomenon.

### Antisense shadow candidates among expressed orphan genes

We next asked whether ASCs could influence the interpretation of metatranscriptomic data. In an analysis of 4,969 human gut metatranscriptomic libraries, 217,680 of the 631,104 predicted orphan genes were classified as expressed orphan genes (EOGs), 75,439 showed detectable RNA coverage but did not meet the expression criteria, and 337,985 had no detectable coverage^8^.

Overall, 98,453 (45.23%) of the 217,680 EOGs were classified as ASCs. We found that 91,977 (93.42%) of these ASCs did not overlap any opposite-strand CDS in the original UHGG v1.0 annotations. However, when we allowed partial genes at contig ends, Pyrodigal predicted an overlapping CDS on the opposite strand at these 91,977 loci. We next asked whether ASCs were more likely to be classified as EOGs. The results indicated that, among all 631,104 predicted orphan genes, 98,453 (51.44%) of the 191,397 ASCs were classified as EOGs, compared with 119,227 (27.12%) of the remaining 439,707 predicted orphan genes. These findings suggest that transcriptional evidence alone may be insufficient to distinguish genuine orphan genes from antisense shadow candidates, potentially due to condition-specific expression changes.

### Accumulation of antisense shadow candidates with increasing genomic sampling

As metagenomic sequencing data continue to grow, more genome assemblies are being uploaded to public databases. Because protein-coding genes interrupted at contig ends can give rise to ASCs, we asked whether including more metagenome-assembled genomes (MAGs) of the same species in a protein catalog would increase the number of ASCs.

To investigate this possibility, we selected bacterial species represented by at least 100 MAGs from at least five studies in the latest release of the UHGG catalog (v3.0). A total of 229 bacterial species met these criteria. We then randomly selected 100 MAGs from different samples for each species, yielding 22,900 MAGs.

We then repeated gene prediction for each MAG using Pyrodigal with and without the closed-end setting. We then progressively increased the number of MAGs analyzed for each species from 1 to 2, 5, 10, 20, 50, and 100. At each step, we clustered the protein sequences derived from the original gene annotations within each species using MMseqs2 at 50% amino acid sequence identity and 80% target sequence coverage, following the clustering parameters used to construct the UHGP-50 catalog^4^. We defined hypothetical protein families as those in which all members were annotated as hypothetical proteins. Then, we calculated the proportion of these families composed entirely of ASCs.

Interestingly, the median proportion of hypothetical protein families composed entirely of ASCs increased from 0.36% when we analyzed only one MAG per species to 5.86% when we included 100 MAGs (Fig. 3a). Additionally, at 100 MAGs per species, this proportion was positively correlated with each species’ median genome GC content (Spearman’s ρ = 0.81, Fig. 3c).

**Figure 3.**
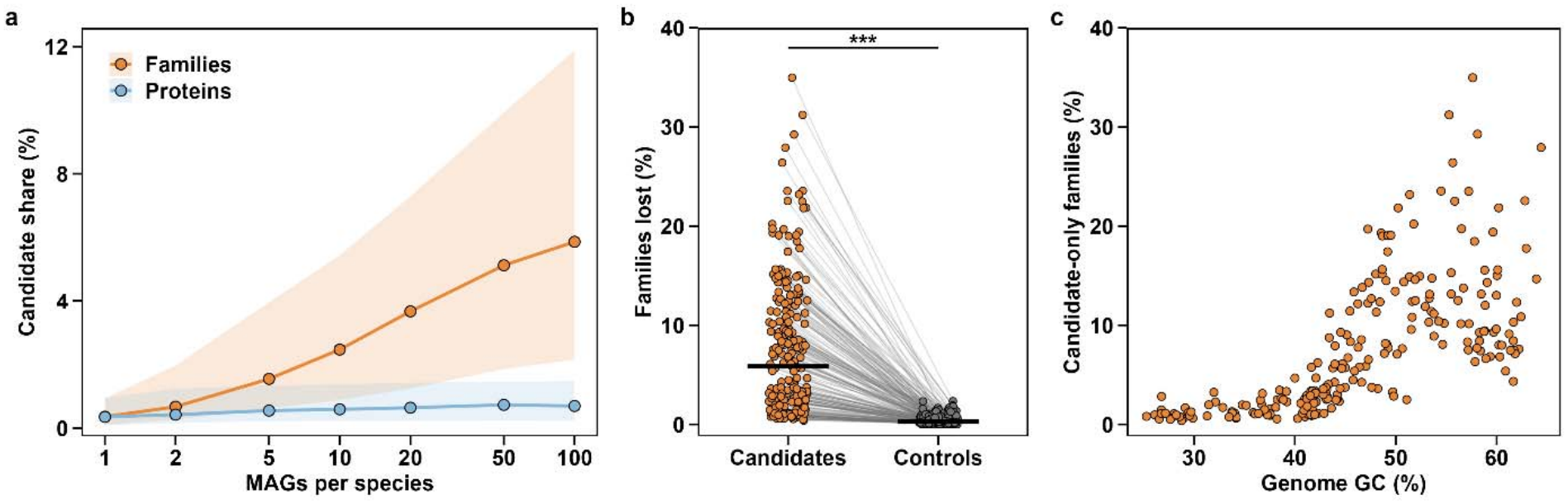
ASCs in 229 species. (a) Percent of hypothetical protein families composed entirely of candidates (orange) and percent of hypothetical proteins that were candidates (blue). Points show medians and shaded areas show interquartile ranges. (b) Percent of hypothetical protein families lost after removing candidates or matched controls (*** *P* < 0.001). (c) Percent of candidate-only families at 100 MAGs against genome GC content. Each point is one species.

We further tested whether ASC occurrence was associated with contig fragmentation within each species. The result indicated that, in all 229 species, the proportion of predicted proteins classified as ASCs per MAG was negatively correlated with assembly N50 and positively correlated with the number of contigs (median Spearman’s ρ = −0.77 and 0.79, respectively), which aligned with our previous observation that C2 and C4 were associated with more fragmented genome assemblies (Fig. 1b).

We next assessed the extent to which antisense shadow candidates contributed to the apparent diversity of hypothetical proteins in the latest UHGG v3.0 catalog. For example, a protein shared among 100 strains of the same species may be clustered into a single protein family. However, if the corresponding gene is interrupted at different positions in different assemblies, distinct ORFs may be predicted on its opposite strand and clustered into different protein families.

From the 50,944,294 predicted proteins in the 22,900 selected MAGs, we removed 235,356 antisense shadow candidates and reclustered the remaining 50,708,938 proteins within each species. Interestingly, although ASCs accounted for only 0.46% of all predicted proteins, their removal reduced the number of hypothetical protein families by 6.48%, from 1,549,525 to 1,449,188. Removing an equal number of control proteins matched by MAG, annotation status, and protein length reduced the number of hypothetical protein families by only 0.42% (Fig. 3b). Similarly, Tonkin-Hill et al. reported that annotation errors associated with genome fragmentation can inflate accessory-genome estimates in pangenome analyses^24^. Our findings suggest that accumulating ASCs may contribute to the apparent increase in protein family diversity as more MAGs are added to public databases.

Previous studies have addressed spurious gene predictions on the opposite strands of longer protein-coding genes^25,26^. Additionally, Lui and Nielsen reported that enabling the closed-end option in Prodigal had little effect on gene prediction performance in 1,559 complete genomes^27^. In contrast, our results indicate that this setting can contribute to ASCs in fragmented genome assemblies.

## Conclusion

In this study, we found that closed-end gene prediction in fragmented genome assemblies can produce antisense shadow candidates (ASCs). Among the 631,104 predicted orphan genes in the human gut microbiome, 191,397 (30.33%) were classified as ASCs. We also found that ASCs may influence metatranscriptomic data interpretation and increase the number of estimated hypothetical protein families.

Our study has several limitations. First, we classified ASCs based on changes in gene predictions with and without the closed-end setting. Therefore, we cannot exclude the possibility that some ASCs encode functional proteins. Strand-specific RNA sequencing and metaproteomic analyses will be required to determine whether individual ASCs are transcribed and translated. Second, our analysis of ASC accumulation was limited to 229 well-sampled bacterial species in the human gut microbiome. Whether similar patterns occur in other microbial communities remains to be investigated.

Taken together, our findings suggest that more ASCs may be introduced as MAG databases grow, and that allowing partial genes at contig ends may improve the annotation of fragmented MAGs.

## Data and code availability

The analysis scripts used to generate the figures in this paper are available at https://github.com/Genan1123/Antisense-Shadow-ORFs. Fig. 2 was made using BioRender (Created in https://BioRender.com).

## AI use disclosure

The authors used Gemini 4 Carbon (Google) and Claude Mythos 5.2 (Anthropic) to develop and run analysis scripts, search the literature, and verify citations. The authors designed the study, reviewed all analysis code, verified all analyses and results, drafted the manuscript, and take full responsibility for the accuracy and integrity of the work.

## Acknowledgements

We acknowledge the Bioinformatics Research Center (BRC) at North Carolina State University for computational resources, Biohub for access to the ESMC-6B and ESMFold2.1-Fast models, and Google for providing us access to Gemini models.

## Author contributions

G.W. conceived and executed the study and drafted the manuscript. N.C. supervised the work and edited the manuscript.

